# Oncogenic KRAS Promotes Desmoplastic and Immune Suppressive Remodeling Through CD73-Adenosine Signaling in Intrahepatic Cholangiocarcinoma

**DOI:** 10.64898/2026.12.07.771986

**Authors:** Khadija Turabi, Kanchan Singh, Thomas C. Caffrey, Dominick J. DiMaio, Jean L. Grem, Michael A. Hollingsworth, Paul M. Grandgenett, Jesse L. Cox, Kurt W. Fisher, Jennifer M. Bailey-Lundberg

## Abstract

**Background & Aims:** Intrahepatic cholangiocarcinoma (iCCA) is an aggressive malignancy characterized by extensive desmoplasia and immune dysfunction, with limited effective therapeutic options. CD73-generated extracellular adenosine is a key regulator of tumor-promoting stromal and immune states, yet whether oncogenic KRAS engages this pathway to remodel the iCCA tumor microenvironment remains unknown.

**Approach & Results:** We developed a lineage-restricted, inducible *Kras^G12V^* murine model of cholangiocyte-derived iCCA and integrated *in vivo* pharmacologic intervention and histopathologic analysis with *in vitro* transcriptomic, metabolomic, fibroblast, and macrophage analyses to define KRAS-driven tumor microenvironment interactions. Graded *Kras^G12V^* activation produced progressively aggressive iCCA with reduced survival, pERK^T202/T185^ activation, expansion of SOX9+ malignant cells, and marked upregulation of CD73, while RAS inhibition reduced *NT5E* expression, which encodes CD73, and *ADORA2B*, which encodes the A_2B_ adenosine receptor. CD73 inhibition reduced SOX9-positive tumor cells, fibroblast activation, collagen deposition, and immunosuppressive myeloid features. Conditioned media from CD73-inhibited iCCA cells altered *TGF*β and extracellular matrix-associated transcriptional programs in fibroblasts. Adenosine supplementation restored *FAP* and *TGF*β*1* expression, whereas A_2B_ receptor blockade suppressed these responses, along with metabolomic evidence of reduced extracellular adenosine in the secretome of the iCCA cells following CD73 inhibition.

**Conclusions:** These findings establish a graded *Kras^G12V^* model of cholangiocyte-derived iCCA and identify CD73-derived adenosine as a mediator of oncogenic KRAS-associated stromal and immune remodeling, highlighting the CD73-adenosine-A_2B_ axis as a potential therapeutic target for disrupting the tumor-supportive microenvironment.

## INTRODUCTION

Intrahepatic cholangiocarcinoma (iCCA) is an aggressive primary liver malignancy characterized by extensive desmoplasia, immune dysfunction, and limited effective treatment options for advanced disease^1,2^. Although molecular profiling has enabled targeted therapy for selected genomic subgroups, the heterogeneous biology of iCCA continues to contribute to poor long-term outcomes. *KRAS* mutations define a small but clinically relevant subset of iCCA and are associated with poor prognosis^3^. Among individual *KRAS* variants, G12V has been associated with particularly poor overall and disease-free survival, suggesting that allele-specific KRAS biology may influence disease progression^3^. Despite its clinical relevance, the consequences of KRAS^G12V^ activation in the biliary epithelium remain comparatively poorly defined, as established genetically engineered models of KRAS-driven iCCA have predominantly used *Kras^G12D^*, frequently in combination with tumor-suppressor loss^4–6^.

The surrounding microenvironment is also a major determinant of iCCA biology. Cancer-associated fibroblasts (CAFs), extracellular matrix, macrophages, lymphocytes, and other nonmalignant populations comprise a substantial component of these tumors and influence disease progression and therapeutic response^2^. Hepatic stellate cells are a major source of iCCA-associated CAFs, while immune profiling has identified distinct inflamed, immune-desert, myeloid-rich, and mesenchymal tumor states^7,8^. Together, these observations highlight the importance of understanding how oncogenic KRAS interacts with the stromal and immune environment of iCCA.

CD73-generated extracellular adenosine provides a potential link between malignant cholangiocytes and these surrounding cellular compartments. The ecto-5’-nucleotidase CD73, encoded by *NT5E*, catalyzes the terminal conversion of extracellular adenosine monophosphate (AMP) to adenosine, which signals through adenosine receptors expressed across malignant, stromal, and immune cells^9^. In solid tumors, extracellular adenosine accumulates in response to hypoxia, inflammation, and tissue stress and can suppress cytotoxic lymphocyte function while also regulating myeloid and stromal cell states^9–11^. Although signaling through the A_2A_ receptor, encoded by *ADORA2A*, is well established as a mediator of immune suppression^12–14^, signaling through the A_2B_ receptor, encoded by *ADORA2B*, has also been implicated in fibroblast and myeloid cell activity, including reinforcement of CD73-associated CAF programs^15^. CD73 has emerged as a clinically relevant candidate in iCCA, where high expression is associated with poor prognosis, enrichment of KRAS alterations, and an immunosuppressive microenvironment characterized by unfavorable lymphoid and macrophage states^16^. Pharmacologic CD73 inhibition can also constrain experimental iCCA and enhance responses to chemotherapy or PD-1 blockade^17^. These findings establish CD73_-_adenosine signaling as a potential regulator of both stromal and immune biology in iCCA, but its contribution to the prominent fibrotic compartment remains poorly defined.

How oncogenic KRAS engages CD73-adenosine signaling to influence fibroblasts and immune cells in iCCA remains unclear. This question is particularly relevant in the context of *Kras^G12V^*, for which the consequences of oncogenic activation in mature cholangiocytes and the surrounding microenvironment are not well understood. Here, we used an inducible HNF1β-directed murine model in which *Kras^G12V^* is activated in mature cholangiocytes within the liver. Together with pharmacologic inhibition of CD73 and conditioned media coculture studies, we examine tumor cell interactions with hepatic stellate cells and macrophages. Using these complementary approaches, we investigated how *Kras^G12V^* activation influences iCCA progression and whether CD73-dependent extracellular adenosine contributes to epithelial, stromal, and immune states within the tumor microenvironment.

## RESULTS

### Graded *Kras^G12V^* activation drives aggressive cholangiocarcinoma arising from mature cholangiocytes

To determine the clinical relevance of oncogenic *KRAS* in iCCA, we first analyzed the spectrum and prognostic significance of *KRAS* alterations in patient datasets from cBioPortal^18–20^. G12D and G12V represented the predominant *KRAS* variants in the analyzed cohort (**Fig. 1A**). Patients harboring *KRAS* mutations exhibited significantly shorter overall survival than patients with wild-type KRAS tumors (*KRAS^G12V^* vs. wt *KRAS*: *p* < 0.0001; *KRAS^G12D^* vs. wt *KRAS*: *p* < 0.001; other *KRAS* mutations vs. wt *KRAS*: *p* < 0.01) (**Fig. 1B**). These findings supported the development of a genetically defined model to interrogate the consequences of oncogenic *KRAS* signaling in the biliary epithelium.

**Figure 1.**
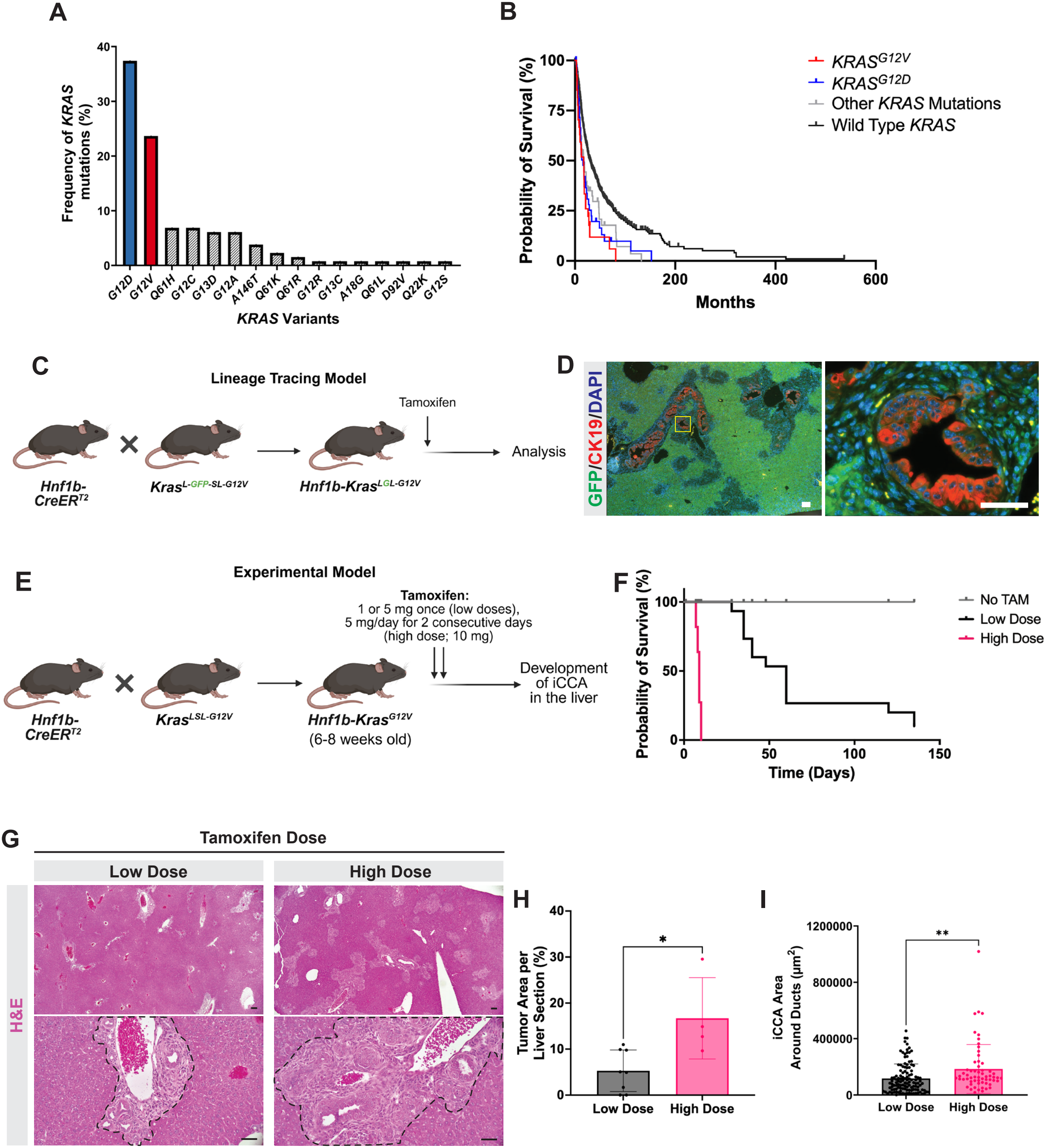
Inducible cholangiocyte-specific *Kras^G12V^* activation drives dose-dependent intrahepatic cholangiocarcinoma development and reduces survival. (A) Distribution of KRAS mutation variants among *KRAS*-mutant cholangiocarcinoma cases (n = 184) in the cBioPortal Dataset. (B) Kaplan–Meier overall survival of patients harboring *KRAS^G12V^* (n = 27), *KRAS^G12D^* (n = 40), or other *KRAS* mutations (n = 50) compared with wild-type *KRAS* (wt *KRAS;* n = 913). *KRAS^G12V^* vs. wt *KRAS*: *p* < 0.0001; *KRAS^G12D^* vs. wt *KRAS*: *p* < 0.001; other *KRAS* mutations vs. wt *KRAS*: *p* < 0.01. Statistical significance was determined using the log-rank (Mantel–Cox) test in the cBioPortal Dataset. (**C**) Lineage tracing model - Generation of an inducible cholangiocyte-specific *Kras^G12V^* model. *CAG-lox-GFP-stop-lox-Kras^G12V^* (*Kras^L-GFP-SL-G12V^*) mice were crossed with *Hnf1b-CreER^T2^* mice to generate an inducible cholangiocyte-specific *Hnf1b*-*Kras^LGL-G12V^* model. Tamoxifen (TAM) administration induces Cre-mediated recombination of the *Kras^L-GFP-SL-G12V^* allele in HNF1β+ cholangiocytes, resulting in *Kras^G12V^* expression and loss of GFP. (**D**) Lineage tracing by immunofluorescence for GFP and CK19 (a biliary marker) revealing that intrahepatic cholangiocarcinoma (iCCA) lesions arise from mature cholangiocytes. The image on the right shows a magnified view of the lesion (in the yellow box) indicated in the image on the left. Scale bar is 50 µm. (**E**) Experimental model - Inducible cholangiocyte-specific *Hnf1b*-*Kras^G12V^* model for studying iCCA. TAM administration activates *Hnf1b-CreER^T2^*, mediating recombination of the *CAG-lox-stop-lox-Kras^G12V^* (*Kras^LSL-G12V^*) allele and inducing *Kras^G12V^* expression in HNF1β+ cholangiocytes. (**F**) Kaplan–Meier overall survival curve of *Hnf1b*-*Kras^G12V^* mice treated with low-dose TAM (pooled 1 and 5 mg groups; n = 17 mice), high-dose TAM (10 mg; n = 12 mice), or no TAM (n = 26). Low TAM vs. no TAM: *p* < 0.001; high TAM vs. no TAM: *p* < 0.0001; high TAM vs. low TAM: *p* < 0.0001. Statistical significance was determined using the log-rank (Mantel–Cox) test. (**G**) Representative H&E-stained liver sections from *Hnf1b*-*Kras^G12V^* mice treated with low or high-dose of TAM. The bottom row shows magnified views of iCCA lesions (outlined in black) from the indicated groups. Scale bars are 50 µm. (**H**) Quantification of percent of total liver area occupied by cholangiocarcinoma lesions following increasing *Kras* recombination (n = 8 low and n = 4 high-dose mice). (**I**) Quantification of mean iCCA areas surrounding bile ducts with increasing *Kras* recombination (n = 20 lesions quantified per mouse; each data point represents one lesion). Statistical analysis for panels H and I was performed using unpaired t test. Data are presented as mean ± SD. \**p* < 0.05, \*\*\**p* < 0.001.

To evaluate the specificity of *Hnf1b*-directed recombination using the *Rosa^mTmG^* reporter mice crossed to *Hnf1b-CreER^T2^* mice to evaluate expression of GFP in specific cells in the liver after tamoxifen (TAM)-induced recombination (**Supplementary Fig. 1A**). GFP expression was restricted to HNF1β-expressing bile ducts and was absent from surrounding hepatocytes (**Supplementary Fig. 1B**), confirming biliary-specific recombination. In complementary lineage tracing experiments, *Hnf1b-CreER^T2^* mice were crossed with *CAG-lox-GFP-stop-lox-Kras^G12V^* (*Kras^L-GFP-SL-G12V^*) mice. In these mice GFP expression is lost upon allelic recombination of the *loxP* sites and *Kras^G12V^* expression is induced (**Fig. 1C**). We observed that the GFP-negative lesions expressed the biliary marker CK19, establishing that the resulting neoplastic lesions originated from mature cholangiocytes (**Fig. 1D**).

We next induced *Kras^G12V^* in HNF1β+ cholangiocytes to determine whether the extent of oncogenic recombination affected disease progression (**Fig. 1E**). Increasing *Kras^G12V^* activation produced a striking dose-dependent phenotype. High-dose (10 mg) of TAM resulted in rapid mortality, whereas animals receiving low-dose (1 or 5 mg) TAM developed disease with significantly longer latency; untreated mice remained disease free over the observation period (Low TAM vs. no TAM: *p* < 0.001; high TAM vs. no TAM: *p* < 0.0001; high TAM vs. low TAM: *p* < 0.0001). Mice receiving 1 or 5 mg tamoxifen exhibited variable neoplastic progression and survival and were therefore collectively classified as the low-dose group. Some of the low-dose mice remained healthy until euthanasia at 16 weeks, whereas others survived 6 weeks on average. In contrast, mice receiving the high-dose survived only 10–14 days (**Fig. 1F**).

Histological examination identified iCCA in six of eight mice in the combined low-dose group and all four mice in the high-dose group. Low-dose mice exhibited a spectrum of neoplastic progression, with both preneoplastic lesions and established tumors arising from the bile ducts. Increasing *Kras^G12V^* recombination was associated with greater tumor burden, shown by more extensive iCCA in high-dose animals (**Fig. 1G**; outlined in black). A significant increase in both the fraction of liver occupied by tumor and the area of individual periductal iCCA lesions was observed in the high-dose treated mice (**Fig. 1H,I**). Thus, the extent of biliary *Kras^G12V^* activation determines tumor penetrance and aggressiveness in this model, providing an experimental system to interrogate KRAS-dependent tumor cell and microenvironmental programs.

### Oncogenic KRAS signaling exhibits functional interaction with the CD73 signaling axis

We next examined whether increasing *Kras^G12V^* activation was accompanied by changes in signaling and epithelial tumor phenotype. High-dose tumors exhibited increased phosphorylated ERK1/2 (T202/T185; pERK1/2) compared with low-dose tumors, consistent with enhanced MAPK pathway output (**Fig. 2A,B**). This was accompanied by a marked increase in SOX9-positive cells and greater pan-Cytokeratin (panCK) staining within iCCA regions (**Fig. 2C-F**), indicating expansion of a SOX9-positive biliary epithelial program with increasing oncogenic KRAS activation. Furthermore, CD73 staining was also significantly higher in the high-dose tumors in comparison to the low-dose mice, both groups exhibited marked CD73 expression in iCCA tumor cells (**Fig. 2G,H**).

**Figure 2.**
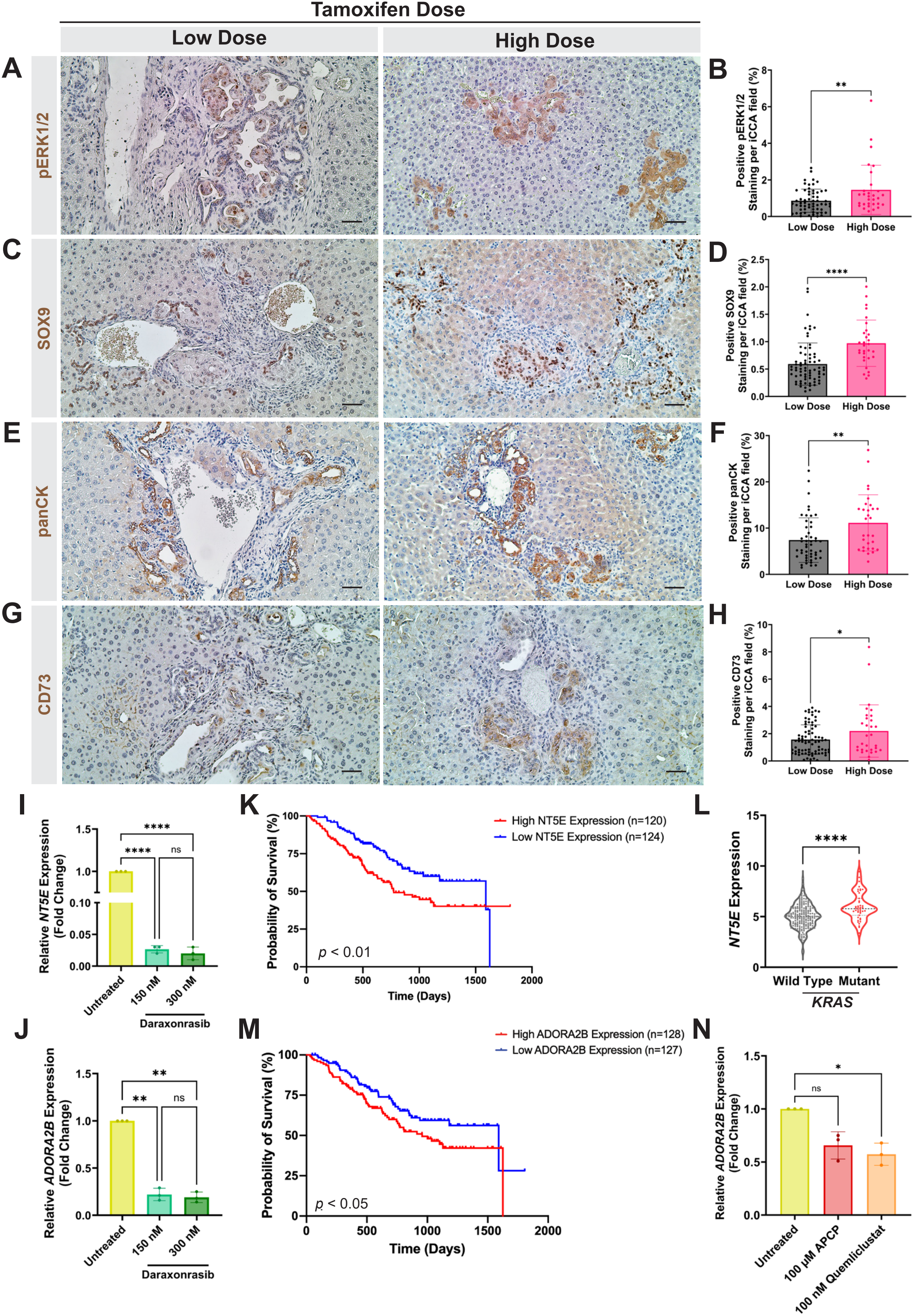
Oncogenic KRAS activity is associated with CD73 signaling in cholangiocarcinoma. Representative immunohistochemical staining for (**A**) pERK1/2 (T202/T185), (**C**) SOX9, (**E**) panCK, and (**G**) CD73 in liver sections from *Hnf1b*-*Kras^G12V^* mice treated with low and high-dose of TAM. Scale bars are 50 µm. Quantification of percent positive staining within iCCA regions for (**B**) pERK1/2 (T202/T185) (n = 6 low and n = 3 high-dose mice; 10 fields per mouse), (**D**) SOX9 (n = 7 low and n = 3 high-dose mice; 10 fields per mouse), (**F**) panCK (n = 5 low and n = 2 high-dose mice; 10 fields per mouse), and (**H**) CD73 (n = 7 low and n = 3 high-dose mice; 10 fields per mouse). Statistical analysis for panels B, D, F and H was performed using unpaired t test. Relative expression of (**I**) *NT5E* and (**J**) *ADORA2B* in *KRAS^G12V^*-mutant RBE iCCA cells treated with the multiselective RAS(ON) inhibitor, daraxonrasib (150 nM or 300 nM) for 24 h, determined by RT-qPCR. (**K**) Kaplan–Meier overall survival of patients with CCA stratified by high versus low *NT5E* expression (n = 244; *p* < 0.01) in the FU-iCCA dataset. (**L**) *NT5E* expression in CCA patients harboring wild type (n = 212) versus mutant *KRAS* (n = 43) in the FU-iCCA dataset. Statistical analysis was performed using unpaired t test. (**M**) Kaplan–Meier overall survival of patients with CCA stratified by high vs low *ADORA2B* expression (n = 255; *p* < 0.05) in the FU-iCCA dataset. (**N**) Relative *ADORA2B* expression in RBE cells treated with CD73 inhibitors, APCP (100 µM) or quemliclustat (100 nM), for 48 h, determined by RT-qPCR. Statistical analysis for panels I, J and N was performed using paired one-way repeated measures ANOVA with Tukey’s multiple comparisons test. Gene expression is shown as fold change relative to the untreated RBE cells (n = 3 independent experiments). Statistical significance for panels K and M was determined using the log-rank (Mantel–Cox) test. Patients were stratified into high and low groups using the median expression as the cutoff. Data are presented as mean ± SD. ns, not significant; \**p* < 0.05; \*\**p* < 0.01; \*\*\*\**p* < 0.0001.

Since the enzymatic activity of CD73 generates extracellular adenosine, we also asked whether *ADORA2B*, (which encodes the adenosine A_2B_ receptor), a component of the adenosine signaling pathway, along with *NT5E* (encodes CD73) was regulated by oncogenic KRAS. In *KRAS^G12V^*-mutant RBE iCCA cells, treatment with daraxonrasib (RMC-6236), a multiselective RAS(ON) inhibitor, markedly decreased the expression of both *NT5E* and *ADORA2B* at 150 nM and 300 nM concentrations (**Fig. 2I,J**). These findings indicate that sustained oncogenic KRAS activity contributes to maintenance of the CD73-A_2B_ signaling axis. We next assessed the clinical relevance of CD73 signaling in iCCA by examining its association with patient prognosis and *KRAS* mutational status. In the FU-iCCA human cohort, high *NT5E* expression, defined as expression above the median mRNA transcript level, was associated with significantly reduced overall survival (p < 0.01) (**Fig. 2K**), and *NT5E* expression was significantly higher in patients with *KRAS*-mutant than in *KRAS* wild-type iCCA tumors (**Fig. 2L**), further linking oncogenic KRAS and CD73 in human disease. Consistent with the potential clinical relevance of this pathway, patients in the FU-iCCA cohort with high *ADORA2B* expression, defined as expression above the median mRNA transcript level, had significantly worse overall survival than patients with low *ADORA2B* expression (p < 0.05) (**Fig. 2M**)^21^. Direct blockade of CD73 with either adenosine 5’-(α,β-methylene)diphosphate (APCP) or quemliclustat also decreased *ADORA2B* expression, with the reduction reaching statistical significance following quemliclustat treatment (**Fig. 2N**). However, CD73 inhibition did not significantly decrease the proportion of CD73-positive RBE cells or *NT5E* transcript abundance (**Supplementary Fig. 2A,B**). Additionally, CD73 expression was observed in tumor cells in cholangiocarcinoma patient samples obtained through UNMC’s Rapid Autopsy Program (**Supplementary Fig. 3**). Together, these data support functional interaction between oncogenic KRAS signaling and the CD73-A_2B_ axis in iCCA.

### CD73 blockade suppresses the aggressive SOX9-positive tumor phenotype

To directly assess the contribution of CD73 activity *in vivo*, high-dose *Hnf1b*-*Kras^G12V^* mice were treated with the CD73 inhibitor APCP, beginning on day 3 after tamoxifen-induced recombination and continuing on alternate days until a humane endpoint was reached (**Fig. 3A**). Histologic assessment showed comparable percentages of liver area occupied by tumor and mean areas of periductal iCCA lesions between control and APCP-treated mice (**Fig. 3B-D**; outlined in black). Despite the lack of reduction in tumor burden, APCP treatment substantially altered the phenotype of the residual tumors. CD73-positive staining was markedly decreased following APCP treatment (**Fig. 3E,F**), accompanied by significant reductions in SOX9 and panCK staining (**Fig. 3G-J**). In contrast, pERK1/2 was not significantly altered by APCP treatment (**Fig. 3K,L**). These data show that CD73 blockade selectively disrupts a SOX9-positive epithelial tumor state downstream of oncogenic KRAS, suggesting that CD73-dependent signaling contributes to tumor biology through mechanisms extending beyond direct regulation of tumor growth.

**Figure 3.**
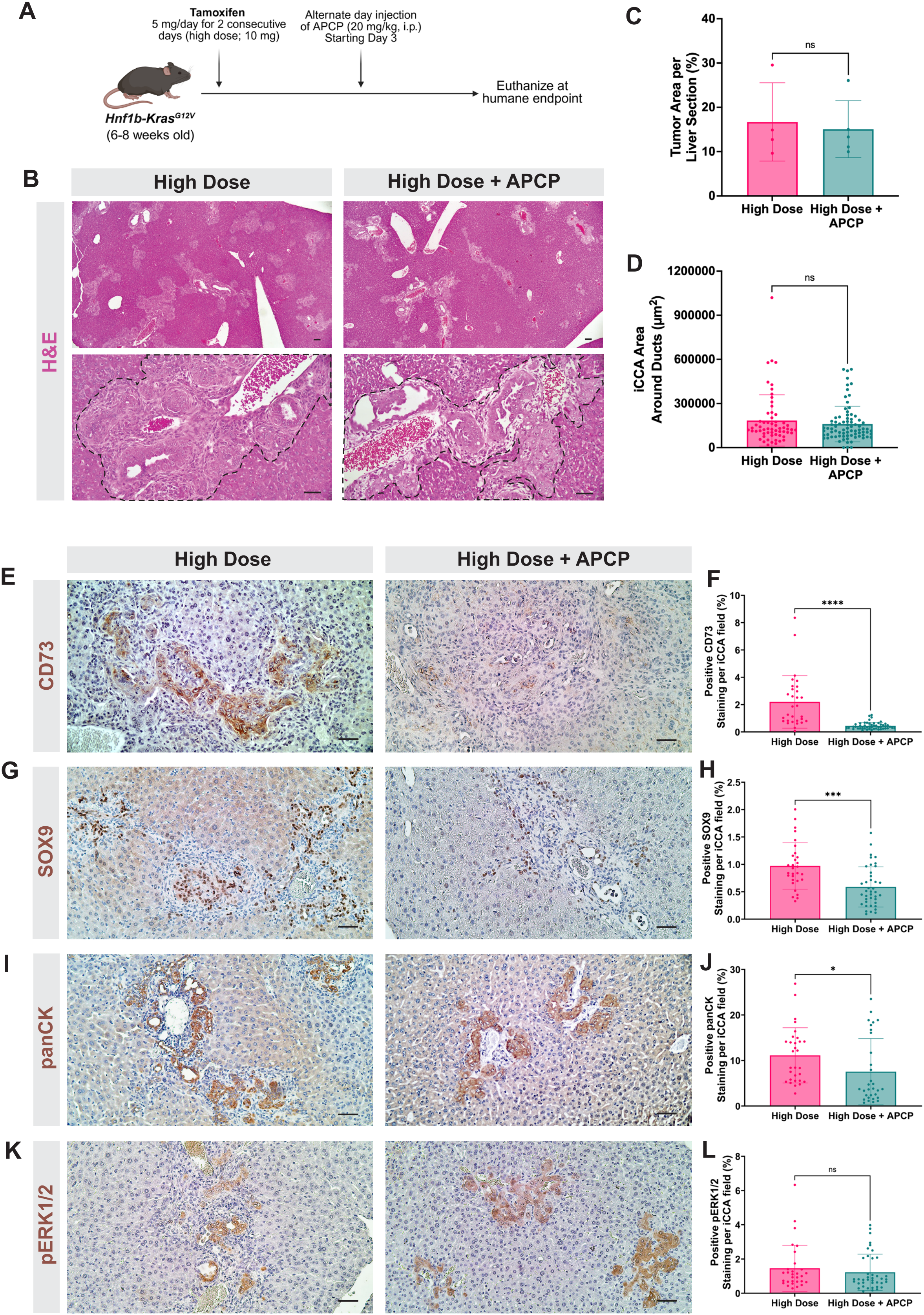
Pharmacologic CD73 inhibition reduces the SOX9-positive tumor state in *Kras^G12V^*-driven iCCA. (**A**) Experimental strategy for APCP treatment in the inducible cholangiocyte-specific *Kras^G12V^* model. *Hnf1b*-*Kras^G12V^* mice received high-dose tamoxifen to induce *Kras^G12V^* recombination in cholangiocytes, followed by intraperitoneal (i.p.) APCP (20 mg/kg) administered on alternate days (beginning day 3) until a humane endpoint was reached. (**B**) Representative H&E-stained liver sections from high-dose TAM and high-dose TAM + APCP-treated mice. The right column shows magnified views of iCCA lesions (outlined in black) from the indicated groups. Scale bars are 50 µm. (**C**) Quantification of percent of liver area occupied by iCCA lesions in mice treated with TAM alone (n = 4 mice) or TAM plus APCP (n = 5 mice). (**D**) Quantification of mean iCCA areas surrounding bile ducts in mice treated with TAM alone or TAM plus APCP (n = 20 lesions per mouse in each group). Representative staining for (**E**) CD73, (**G**) SOX9, (**I**) panCK, and (**K**) pERK1/2 (T202/T185) in liver sections from high-dose TAM and high-dose TAM + APCP-treated mice. Scale bars are 50 µm. Quantification of percent positive staining within iCCA regions for (**F**) CD73 (n = 3 high-dose and n = 5 high-dose + APCP-treated mice; 10 fields per mouse), (**H**) SOX9 (n = 3 high-dose and n = 4 high-dose + APCP-treated mice; 10 fields per mouse), (**J**) panCK (n = 2 high-dose and n = 3 high-dose + APCP-treated mice; 10 fields per mouse), and (**L**) pERK1/2 (n = 3 high-dose and n = 4 high-dose + APCP-treated mice; 10 fields per mouse). Statistical analysis for panels C, D, F, H, J, K and L was performed using unpaired t test. Data are presented as mean ± SD. ns, not significant; **, *p* < 0.01; ***, *p* < 0.001; ****, *p* < 0.0001.

### Tumor-derived CD73-adenosine signaling sustains a profibrotic fibroblast state through the A_2B_ receptor

As the CD73-adenosine axis plays a role in shaping the tumor microenvironment we first looked at the fibroblast compartment within the tumors. Histologic analysis revealed a marked reduction in the stromal compartment following CD73 inhibition *in vivo* (**Fig. 3B-D**). APCP-treated *Kras^G12V^* tumors exhibited significantly reduced αSMA-positive staining compared with high-dose controls (**Fig. 4A,B**), accompanied by a decrease in Picro Sirius Red-positive collagen deposition (**Fig. 4C,D**). These findings suggested that CD73 activity contributes to the desmoplastic phenotype of KRAS^G12V^-driven iCCA.

**Figure 4.**
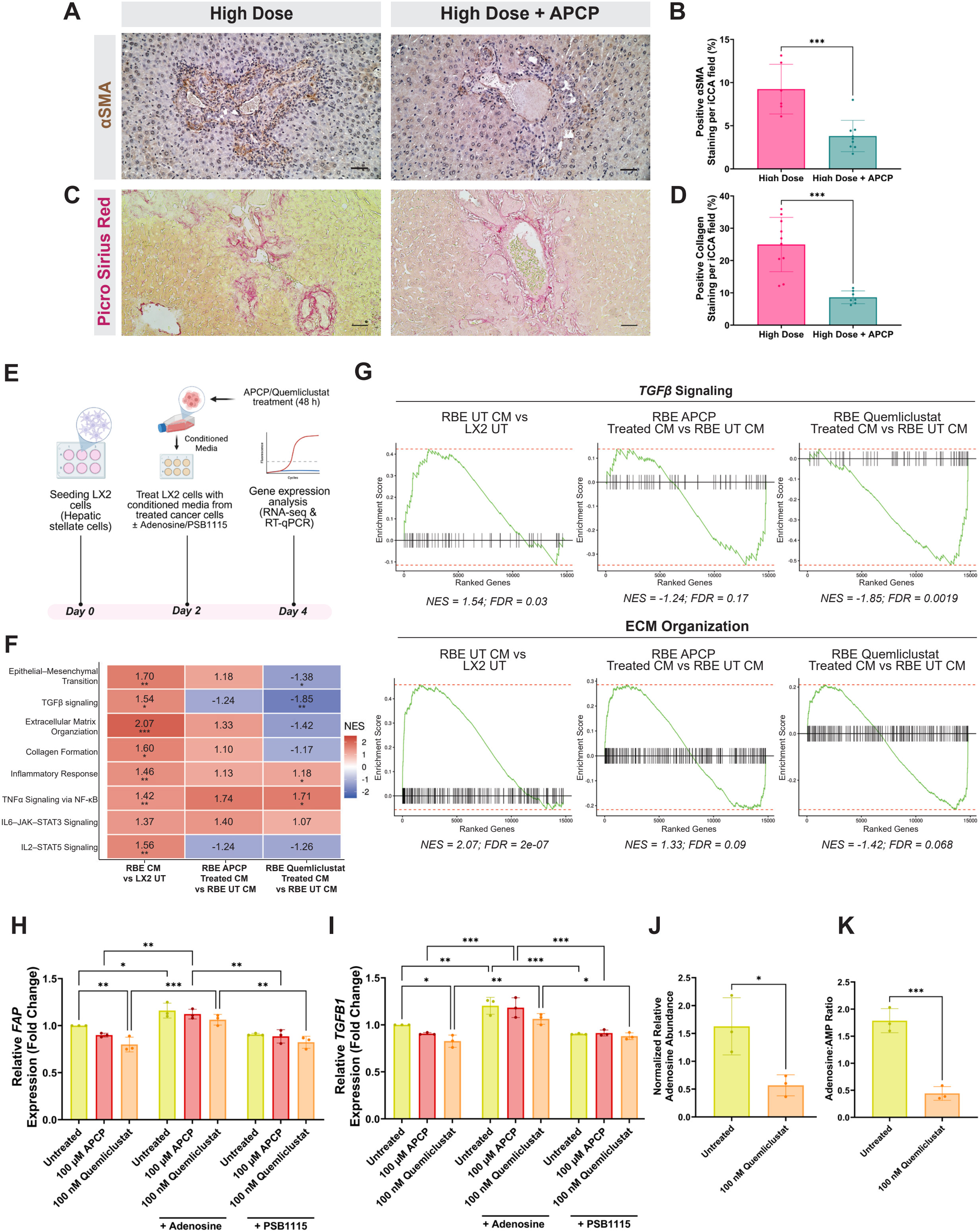
Reduced extracellular adenosine suppresses fibroblast activation and tumor-associated fibrosis in cholangiocarcinoma. (**A**) αSMA immunohistochemical staining of iCCA tumors from high-dose and high-dose plus APCP-treated mice. Scale bars are 50 µm. (**B**) Quantification of αSMA-positive staining within iCCA regions (n = 2 high-dose and n = 3 APCP-treated mice; 3 fields per mouse). (**C**) Picro Sirius Red staining of tumors from high-dose and high-dose plus APCP-treated mice. Scale bars are 50 µm. (**D**) Quantification of Picro Sirius Red-positive collagen staining within iCCA regions (n = 2 high-dose and n = 2 high-dose plus APCP-treated mice; 4–5 fields per mouse). Statistical analysis for panels B and D was performed using unpaired t test. (**E**) Schematic of the LX2 conditioned media (CM) experimental workflow. LX2 hepatic stellate cells were treated with CM collected from RBE CCA cells treated with the CD73 inhibitors, APCP or quemliclustat, followed by gene expression analysis by RNA-seq and RT-qPCR after 48 h. Adenosine or the A_2B_ antagonist, PSB1115, was included in the indicated experimental conditions. (**F**) Heatmap showing normalized enrichment score (NES) from gene set enrichment analysis (GSEA) for fibroblast and inflammatory pathways across the LX2 treated cells. GSEA enrichment plots for (**G**) Top row: TGFβ signaling; Bottom row: extracellular matrix organization comparing RBE untreated (UT) CM versus untreated LX2 cells, RBE APCP-treated CM versus RBE untreated CM, and RBE quemliclustat-treated CM versus RBE untreated CM. NES and false discovery rate (FDR)-adjusted *p* values are indicated for each comparison (n = 2 independent experiments for RNA-sequencing). Relative expression of (**H**) *FAP* and (**I**) *TGF*β*1* in LX2 cells exposed to CM from untreated, APCP-treated (100 µM), or quemliclustat-treated (100 nM) RBE cells under basal conditions and following addition of adenosine (10 µM) or PSB1115 (500 nM). Gene expression is shown as fold change relative to the LX2 cells exposed to conditioned media from untreated RBE cells. Statistical analysis for panels H and I was performed using paired one-way repeated measures ANOVA with Tukey’s multiple comparisons test (n = 3 independent experiments). (**J**) Normalized extracellular adenosine abundance and (**K**) normalized adenosine-to-AMP metabolic ratio in media from untreated or quemliclustat-treated (100 nM) RBE cells, as determined by metabolomic analysis. Metabolite ion signals were normalized to the summed ion signal of all measured metabolites within each sample. Statistical analysis for panels J and K was performed using unpaired t test (n = 3 independent experiments). Data are presented as mean ± SD. \**p* < 0.05; \*\**p* < 0.01; \*\*\**p* < 0.001.

To examine how tumor cell CD73 inhibition affects fibroblast activation, we exposed LX2 hepatic stellate cells to conditioned media (CM) from untreated RBE iCCA cells, or RBE cells treated with APCP or quemliclustat and performed transcriptomic profiling (**Fig. 4E**). Principal component analysis showed clear separation between untreated LX2 cells, and LX2 cells exposed to RBE CM, with additional separation of cells exposed to CM derived from CD73-inhibited RBE cells (**Supplementary Fig. 4A**). Differential expression analysis further indicated broad transcriptional changes induced by untreated RBE CM that were shifted in the opposite direction following exposure to CM from CD73-inhibited tumor cells, particularly following quemliclustat treatment (**Supplementary Fig. 4B**-**D**). Gene set enrichment analysis (GSEA) indicated that untreated RBE CM induced multiple profibrotic and matrix remodeling programs, including *TGF*β signaling, extracellular matrix organization, and collagen formation. In contrast, CM from quemliclustat-treated RBE cells significantly negatively enriched *TGF*β signaling and shifted extracellular matrix organization toward negative enrichment (**Fig. 4F,G**). APCP-treated CM similarly shifted *TGF*β signaling toward negative enrichment, although the transcriptional response was more modest than that observed with quemliclustat.

Consistent with these pathway-level changes, analysis of individual fibroblast- and matrix-associated transcripts identified *THBS1* and *VCAN* as significantly altered genes in the RBE CM-induced fibroblast program (**Supplementary Fig. 4E**). *THBS1*, encoding the extracellular matrix glycoprotein Thrombospondin-1 associated with *TGF*β activation, was significantly increased in LX2 cells exposed to untreated RBE CM and significantly reduced following exposure to CM from quemliclustat-treated RBE cells. Similarly, *VCAN*, encoding the extracellular matrix proteoglycan Versican, was increased by untreated RBE CM and reduced following CD73 inhibition, with the strongest suppression observed following quemliclustat treatment. The enrichment of *TGF*β signaling and extracellular matrix-associated pathways, together with concordant changes in the matrix-associated genes *THBS1* and *VCAN*, suggested that tumor cell CD73 activity influences a broader profibrotic fibroblast program. We performed additional RT-qPCR analysis of *TGF*β*1* and *FAP* as readouts of profibrotic signaling and fibroblast activation. Under basal conditions, LX2 cells exposed to CM from APCP or quemliclustat-treated RBE cells exhibited reduced *FAP* expression relative to cells exposed to untreated RBE CM, with the greatest reduction observed following quemliclustat treatment (**Fig. 4H**). *TGF*β*1* expression showed a similar reduction following exposure to CM from CD73-inhibited RBE cells (**Fig. 4I**). These findings were consistent with the pathway-level transcriptomic changes and further supported a role for tumor cell CD73 activity in maintaining a profibrotic fibroblast state.

We next asked whether this response was dependent on extracellular adenosine signaling. Addition of exogenous adenosine increased *FAP* and *TGF*β*1* expression and partially restored their expression in LX2 cells exposed to CM from CD73-inhibited RBE cells (**Fig. 4H,I**). Conversely, pharmacologic blockade of the adenosine A_2B_ receptor with PSB1115 reduced *FAP* and *TGF*β*1* expression and attenuated the increase observed with adenosine supplementation (**Fig. 4H,I**). The reciprocal effects of adenosine supplementation and A_2B_ blockade therefore support a functional role for adenosine_-_A_2B_ signaling in maintaining the fibroblast-activating effects of iCCA conditioned media. To directly establish that pharmacologic CD73 inhibition altered extracellular purine metabolism, we quantified metabolites in RBE conditioned media. Quemliclustat significantly reduced extracellular adenosine levels (**Fig. 4J**) and decreased the adenosine-to-AMP ratio (**Fig. 4K**), consistent with impaired CD73-mediated conversion of extracellular AMP to adenosine. Taken together, these data connect tumor cell CD73 activity to extracellular adenosine production and A_2B_-dependent fibroblast signaling. Reduced adenosine availability disrupts a *TGF*β and extracellular matrix-associated transcriptional program and is accompanied by reduced fibroblast activation and collagen deposition *in vivo*.

### CD73 inhibition coordinates immune remodeling in *Kras^G12V^*-driven cholangiocarcinoma

Having identified an adenosine-dependent profibrotic fibroblast program, we next asked whether CD73 inhibition was accompanied by broader remodeling of the tumor immune microenvironment. Increasing *Kras^G12V^* activation was associated with progressive loss of cytotoxic immune features. Positive staining for CD8α and Granzyme B was significantly reduced in high-dose tumors, and NK1.1-positive cells were markedly depleted (**Fig. 5A-F**). These findings indicated that increasing oncogenic KRAS activation was accompanied by reduced abundance of cytotoxic immune markers.

**Figure 5.**
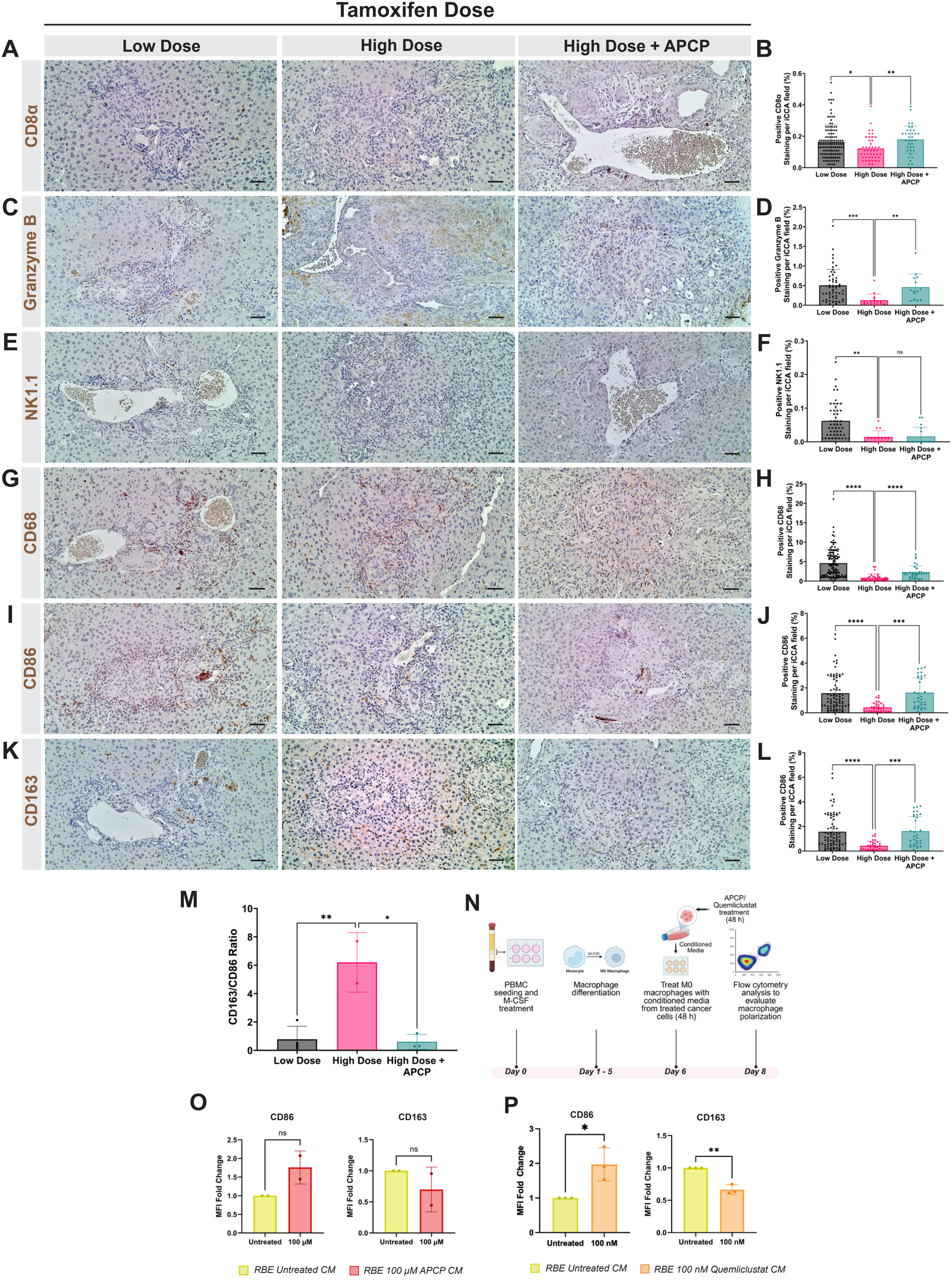
Graded *Kras^G12V^* activation and CD73 inhibition differentially shape the cytotoxic and myeloid immune states in murine iCCA. Representative immunohistochemical staining for (A) CD8α, (C) Granzyme B, (E) NK1.1, (G) CD68, (I) CD86, and (K) CD163 in liver sections from *Hnf1b*-*Kras^G12V^* mice treated with low or high-dose tamoxifen or high-dose tamoxifen plus APCP. Scale bars are 50 µm. Quantification of percent positive staining within iCCA regions for (B) CD8α (n = 8 low-dose, n = 3 high-dose and n = 3 high-dose APCP-treated mice; 10–15 fields per mouse), (D) Granzyme B (n = 8 low-dose, n = 3 high-dose and n = 3 high-dose APCP-treated mice; 5–10 fields per mouse), (F) NK1.1 (n = 7 low-dose, n = 3 high-dose and n = 3 high-dose APCP-treated mice; 10 fields per mouse), (H) CD68 (n = 6 low-dose, n = 2 high-dose and n = 4 high-dose APCP-treated mice; 10 fields per mouse), (J) CD86 (n = 7 low-dose, n = 2 high-dose and n = 3 high-dose APCP-treated mice; 10 fields per mouse), and (L) CD163 (n = 5 low-dose, n = 2 high-dose and n = 4 high-dose APCP-treated mice; 10 fields per mouse). (M) Ratio of CD163/CD86 positive staining across treatment groups (n = 5 low-dose, n = 2 high-dose and n = 3 high-dose APCP-treated mice; each point represents one mouse with paired CD163 and CD86 staining value). Pairwise statistical comparisons for panels B, D, F, H, J, L, and M were performed using unpaired t test. (**N**) Schematic of the *in vitro* macrophage conditioned media experiment. Human peripheral blood mononuclear cells (PBMCs) were differentiated into macrophages for 6 days using macrophage-colony stimulating factor (M-CSF) and subsequently treated for 48 h with conditioned media (CM) collected from RBE CCA cells treated with APCP (100 µM) or quemliclustat (100 nM). Macrophage polarization was assessed by flow cytometry. Relative median fluorescence intensity (MFI) fold change of CD86 and CD163 after exposure to (**O**) APCP-treated CM or (**P**) quemliclustat-treated CM. Statistical analysis was performed using paired one-way repeated measures ANOVA with Tukey’s multiple comparisons test (n = 3 independent experiments for panels O and P). Data are presented as mean ± SD. ns, not significant; \**p* < 0.05; \*\**p* < 0.01; \*\*\**p* < 0.001; \*\*\*\**p* < 0.0001.

The myeloid compartment was similarly altered. High-dose tumors exhibited reduced CD68- and CD86-positive staining relative to low-dose tumors (**Fig. 5G-J**). Although CD163-positive staining was also reduced, the decrease in CD86 was proportionally greater, resulting in a marked increase in the CD163/CD86 ratio (**Fig. 5K-M**). Thus, increasing *Kras^G12V^* activation was associated with a shift toward a CD163-dominant myeloid phenotype. CD73 inhibition reversed several of these immune alterations. APCP treatment increased CD8α- and Granzyme B-positive staining relative to untreated high-dose tumors, whereas NK1.1-positive staining remained low (**Fig. 5A-F**). APCP also increased CD68 and CD86 staining while reducing CD163-positive staining, resulting in normalization of the elevated CD163/CD86 ratio observed in high-dose tumors (**Fig. 5G-M**). Together with the reduction in fibroblast activation and collagen deposition observed following CD73 inhibition, these findings indicate that disruption of the CD73-adenosine axis produces coordinated remodeling of both stromal and immune compartments within the *Kras^G12V^*-driven tumor microenvironment.

We next asked whether changes in tumor cell CD73 activity were sufficient to alter macrophage phenotype independently of the *in vivo* microenvironment. Human PBMC-derived macrophages were exposed to conditioned media from untreated RBE cells or RBE cells treated with APCP or quemliclustat and were then characterized using flow cytometry (**Fig. 5N; Supplementary Fig. 5**). While conditioned media from APCP-treated RBE cells did not significantly alter CD86 and CD163 expression (**Fig. 5O**), conditioned media from quemliclustat-treated RBE cells significantly increased CD86 while reducing CD163 expression (**Fig. 5P**). These changes mirrored the direction of the macrophage phenotype observed *in vivo* and indicate that blocking tumor cell CD73 signaling alters extracellular signals capable of regulating macrophage polarization.

## DISCUSSION

Our findings implicate CD73-derived adenosine in the stromal and immune remodeling associated with *Kras^G12V^*-driven iCCA. Extracellular adenosine appears to function not only as an immunosuppressive metabolite but also as a broad mediator of communication between malignant cholangiocytes and their surrounding microenvironment. The changes observed across epithelial, fibroblast, and immune compartments suggest that CD73 activity helps shape the tissue state in which KRAS-driven tumors develop. This interpretation is relevant given that CD73 inhibition produced marked biological changes despite limited effects on MAPK activity or overall tumor burden, positioning adenosine signaling as a potential link between oncogenic KRAS and microenvironmental remodeling in iCCA.

The inducible *Kras^G12V^* model enables controlled initiation of iCCA in cholangiocytes and provides a system for examining how the extent of oncogenic activation influences tumor progression and the surrounding microenvironment. In a large cohort of surgically treated iCCA, *KRAS* G12 variants were independently associated with inferior outcomes, with G12V showing the strongest association with poor overall survival^3^. The inducible *Kras^G12V^* model allows us to investigate how increasing oncogenic KRAS activation influences disease progression in the biliary epithelium, paralleling our previously reported findings in pancreatic tumorigenesis^22^. Previous work from our laboratory using the same *Hnf1b*-*Kras^G12V^* system showed that increasing recombination in HNF1β-positive pancreatic ducts similarly shifted the phenotype from limited ductal abnormalities toward advanced pancreatic intraepithelial neoplasia and invasive pancreatic ductal adenocarcinoma (PDAC), accompanied by greater MAPK activity, inflammation, and collagen deposition^22,23^. The development of iCCA and PDAC simultaneously also represents an important limitation of the model since *Hnf1b-CreER^T2^* is not restricted to the liver, and animal survival therefore reflects the combined consequences of *Kras^G12V^* activation in biliary and pancreatic ductal cells, not iCCA alone. Nevertheless, the distinct hepatic and pancreatic pathologies underscore the importance of tissue context in shaping the outcome of a common oncogenic driver and raise the possibility that KRAS-driven ductal malignancies share selected epithelial and microenvironmental programs.

In the inducible *Kras^G12V^* iCCA model, the reduction in SOX9-positive tumor epithelium following CD73 inhibition is particularly relevant given the association between high SOX9 expression and aggressive iCCA. Elevated SOX9 has been associated with biliary infiltration, shorter overall survival, and chemoresistance, while experimental studies have linked SOX9 to invasive and treatment-resistant tumor phenotypes^24,25^. In this context, the decline in SOX9 despite persistent pERK1/2 suggests that CD73 inhibition may alter epithelial state without suppressing canonical MAPK signaling. The reduction in SOX9 may therefore reflect a shift away from an aggressive tumor phenotype and may not simply reflect a decrease in tumor cell abundance. As the liver-specific changes reveal remodeling of the iCCA phenotype across epithelial, fibrotic, and immune compartments, such reprogramming may suggest an increase in therapeutic susceptibility, raising the possibility that CD73 inhibition could function as a sensitizing strategy in iCCA even when its direct effects on tumor burden are limited.

The fibrotic compartment provides a particularly strong mechanistic example of this broader remodeling. Hepatic stellate cells are a major source of CAFs in iCCA, where distinct fibroblast populations support tumor progression through extracellular matrix and growth factor programs^7^. Purinergic signaling has also been implicated in hepatic stellate cell activation, with ATP to adenosine metabolism linked to adenosine receptor and *TGF*β/SMAD3 signaling in liver fibrosis^26^. A_2B_-dependent fibroblast activation has been described in other settings, including FAP-positive tumor stroma in melanoma and fibroblast-to-myofibroblast transition in lung fibrosis^27,28^. Consistently, our conditioned media, adenosine rescue, and A_2B_ blockade experiments support a model in which tumor cell CD73-derived adenosine promotes a profibrotic hepatic stellate cell program in iCCA. This interpretation is further supported by previous work from our laboratory showing that CD73 dependent adenosine-A_2B_ signaling regulates fibrosis in duct-derived PDAC^23^, as well as studies in other tumors linking adenosine-A_2B_ signaling to CAF activity^15^. Together, these observations suggest that adenosine-A_2B_ signaling may represent a recurring mechanism by which KRAS-driven ductal tumors engage their stromal microenvironment.

The immune changes following CD73 inhibition are consistent with a shift away from an immunosuppressive tumor environment, although the immune cell abundance alone does not establish improved antitumor function. This immunosuppressive environment observed in the *Kras^G12V^* iCCA model, with KRAS activation, aligns with the growing evidence that oncogenic KRAS helps shape the inflammatory state of iCCA, including myeloid programs that can restrain cytotoxic T cell activity^29^. Adenosine provides a potential link between these compartments, as adenosine receptor signaling can suppress cytotoxic lymphocytes while promoting tumor-supportive myeloid states^9^. Our *in vitro* macrophage conditioned media experiments further suggest that tumor cell CD73 contributes to this interaction by altering the secretome that influences macrophage phenotype, consistent with previous studies showing that malignant cholangiocytes can reprogram macrophages through secreted factors^30^. However, whether the macrophage response observed is mediated directly by adenosine_-_ A_2B_ signaling needs to be defined.

Further studies will be needed to distinguish the relative contributions of tumor, stromal or immune cell CD73, to the altered state of the tumors. Systemic APCP treatment does not resolve the cellular source of CD73 responsible for the *in vivo* phenotype, and the role of A_2B_ in fibroblast activation has so far been determined pharmacologically and not genetically. Likewise, the immune markers measured here define changes in cellular phenotype but do not directly show altered antitumor function. The contribution of concurrent pancreatic disease to the survival endpoint will also need to be resolved through parallel assessment of pancreatic pathology or models that more selectively restrict oncogenic activation to the biliary compartment. These studies will be important for separating changes that accompany CD73 inhibition from those that directly contribute to disease control.

Together, these findings support further evaluation of CD73 inhibition in iCCA and provide a rationale for testing whether combined CD73 and KRAS inhibition can improve therapeutic response. Our data place CD73-dependent adenosine at the interface between oncogenic KRAS and the iCCA microenvironment, linking tumor cell signaling to epithelial state, fibroblast activation, and immune composition. Targeting this pathway may therefore provide a means of disrupting microenvironmental programs that persist even when MAPK activity and bulk tumor burden are minimally affected and may offer a complementary strategy to direct RAS inhibition in RAS-addicted iCCA.

## METHODS

### Transgenic Mouse Models

The Animal Welfare Committee at the University of Texas Health Science Center at Houston approved all animal studies. We purchased *Hnf1b-CreER^T2^* and *mTdTomato-loxP-mGFP* (*Rosa^mTmG^*) mice from Jackson Laboratories. Craig Logsdon at MD Anderson Cancer Center, Houston, TX provided transgenic mice carrying *CAG-lox-stop-lox-Kras^G12V^* (*Kras^LSL-G12V^*) and *CAG-lox-GFP-stop-lox-Kras^G12V^* (*Kras^L-GFP-SL-G12V^*)^31^. To define the hepatic cell populations targeted by HNF1β, we crossed *Hnf1b-CreER^T2^* mice with *Rosa^mTmG^* reporter mice. For the lineage tracing *Hnf1b*-*Kras^LGL-G12V^* model of iCCA, we crossed *Kras^L-GFP-SL-G12V^* reporter mice with *Hnf1b-CreER^T2^* mice. To generate the *Hnf1b*-*Kras^G12V^* experimental model of iCCA, we crossed conditional *Kras^LSL-G12V^* mice with *Hnf1b-CreER^T2^* mice. At 6–8 weeks of age, male and female mice received either 1 or 5 mg tamoxifen (Sigma, T5648) subcutaneously once (categorized as low-dose), or 5 mg per day for 2 consecutive days (categorized as high-dose; 10 mg total). Tissues were harvested, from the experimental animals, at euthanasia upon reaching humane endpoint. Survival statistical analysis was performed using the log-rank (Mantel–Cox) test using GraphPad Prism 10 (GraphPad, San Diego, CA, USA). Statistical significance was defined as *p* < 0.05.

### Drug Administration

Adenosine 5′-(α,β-methylene)diphosphate (APCP; M3763, Sigma-Aldrich) was dissolved in 1× PBS (20-012-050, Gibco) and administered intraperitoneally at 20 mg/kg on alternate days beginning on day 3 after tamoxifen administration and continuing until mice reached humane endpoint criteria.

### Histopathology

Formalin-fixed, paraffin-embedded liver tissue sections (3–5 μm) were prepared for hematoxylin and eosin (H&E) staining, as described previously. Sections were deparaffinized using Histo-Clear (HS-200, National Diagnostics) and rehydrated through a graded ethanol series to water. Slides were stained with hematoxylin, counterstained with eosin, dehydrated through graded ethanol and Histoclear, and mounted with coverslips using Cytoseal™ 60 mounting medium (8310-16, Epredia). All liver pathologies in the mouse model were independently classified by two pathologists at the University of Nebraska Medical Center (UNMC).

### Immunofluorescence and Immunohistochemistry Staining and Quantitative Image Analysis

The immunohistochemistry (IHC) and immunofluorescence (IF) procedures were performed as previously described^22^. Briefly, formalin-fixed, paraffin-embedded tissue sections were processed for antigen retrieval, blocked, and incubated with the appropriate primary and secondary antibodies. IHC signals were developed using 3,3’-diaminobenzidine (DAB), whereas IF signals were visualized using fluorophore-conjugated secondary antibodies. Details of the antibodies used are provided in **Supplementary Table 1**. Picro Sirius Red staining (ab150681, abcam) was performed according to the manufacturer’s protocol. IHC/Picro Sirius Red staining was quantified using ImageJ software (http://imagej.nih.gov/ij/). Stain separation was performed using the Colour Deconvolution2 plugin, and DAB-positive staining was quantified within iCCA regions as the percentage of positively stained area per field. Approximately ten representative fields were analyzed per tissue section. Groups were compared using the unpaired t test using GraphPad Prism 10 (GraphPad, San Diego, CA, USA). Statistical significance was defined as *p* < 0.05.

### Cell Lines

RBE human intrahepatic cholangiocarcinoma cells (icell-h265, cells-online) were grown in RPMI medium (SH30027FS, Cytiva HyClone) containing 10% (v/v) FBS (35-011-CV, Corning) and 100 U/mL Penicillin-Streptomycin (15140-122, Gibco). LX2 human hepatic stellate cells (SCC064, Sigma-Aldrich) were grown in RPMI medium containing 2% (v/v) FBS and 100 U/mL Penicillin-Streptomycin. All cell lines were maintained at 37 °C in a humidified 5% CO_2_ atmosphere. Cell lines were routinely tested for mycoplasma contamination using PCR (ab289834, Abcam).

### LX2 Coculture Assay

Conditioned media were collected from untreated RBE cells and cells treated with 100 µM APCP (M3763; Sigma-Aldrich) or 100 nM quemliclustat (HY-125286; MedChemExpress) for 48 h. LX2 cells were subsequently cultured for 48 h in a 1:1 mixture of tumor cell conditioned media and fresh culture medium containing 2% FBS. Untreated LX2 cells cultured in fresh 2% medium served as controls. Where indicated, adenosine (10 µM) (HY-B0228, MedChemExpress) or the A_2B_ adenosine receptor antagonist PSB1115 (500 nM) (2009, Tocris Bioscience) was added to LX2 cultures, every 24 h. Following treatment, cells were harvested for RNA isolation and gene expression analysis.

### RNA Isolation and RT-qPCR

RNA was isolated from RBE cells following treatment with 100 µM APCP or 100 nM quemliclustat for 48 h, or 150 or 300 nM daraxonrasib (HY-148439; MedChemExpress) for 24 h, using the RNeasy Plus Mini Kit (74134; QIAGEN). RNA was also isolated from LX2 cells following the conditioned media treatments described above and from untreated LX2 controls using the same kit. cDNA was synthesized using the RevertAid First Strand cDNA Synthesis Kit (K1621, Thermo Fisher Scientific). Quantitative reverse-transcription PCR (RT-qPCR) was performed with SYBR Green Master Mix (A25777, Applied Biosystems) on a QuantStudio 3 system (Applied Biosystems). PCR primer sequences used in the study are listed in **Supplementary Table 2**. The *RPLP0* gene was used for normalization. Statistical analysis was performed using paired one-way repeated measures ANOVA with Tukey’s multiple comparisons test using GraphPad Prism 10 (GraphPad, San Diego, CA, USA). Statistical significance was defined as *p* < 0.05.

### RNA Sequencing and Analysis

Total RNA was isolated from LX2 cells following conditioned media treatment and submitted to Novogene for RNA sequencing. RNA quality and integrity were assessed prior to library preparation. Sequencing libraries were generated following mRNA enrichment and sequenced using paired-end sequencing on an Illumina NovaSeq X Plus platform using 150 bp paired-end reads (PE150), targeting approximately 20 million read pairs per sample. Raw sequencing reads were filtered to remove adapter contaminated reads, reads containing >10% undetermined nucleotides, and reads in which >50% of bases had a quality score <5. Clean reads were aligned to the human reference genome (Homo sapiens GRCh38/hg38) using HISAT2 v2.2.1 with default parameters. Gene level read counts were generated using featureCounts v2.1.1, and fragments per kilobase of transcript per million mapped reads values were calculated for normalized gene expression representation.

For differential expression analysis, raw gene counts were analyzed in R using DESeq2. Genes with low overall read counts were excluded from analysis. Differential expression was assessed between the indicated experimental groups using the DESeq2 Wald test, with adjusted p < 0.05 considered significant unless otherwise specified. Principal component analysis was performed using normalized expression data to evaluate sample-level transcriptional variation. Gene set enrichment analysis (GSEA) was performed using the ‘fgsea’ R package with genes ranked according to the DESeq2 Wald statistic. Hallmark, Reactome and Gene Ontology Biological Process gene sets were obtained from the Molecular Signatures Database (MSigDB) using the ‘msigdbr’ package. Pathway enrichment was summarized using normalized enrichment scores (NES), with false discovery rate-adjusted *p* values used to assess enrichment significance. Heatmaps were generated from normalized expression data using the ‘pheatmap’ package.

### LC-MS Metabolomic Analysis

RBE cells were left untreated or treated with 100 nM quemliclustat for 48 h. Conditioned media were then collected, flash-frozen, and submitted to the University of Iowa Metabolomics Core Facility for processing. Conditioned media samples were subjected to polar metabolite extraction using acetonitrile:methanol:water (2:2:1, v/v/v) containing nine stable isotope-labeled internal standards. A total of 620 µL extraction solvent was added to each sample, with the water content adjusted to account for the aqueous volume of the conditioned media. Samples were rotated at −20 °C for 1 h and centrifuged for 10 min. A 100-µL portion of the resulting supernatant was transferred to a fresh microcentrifuge tube and dried under vacuum using a SpeedVac concentrator. Dried extracts were reconstituted in 50 µL acetonitrile:water (1:1, v/v), vortexed, incubated at −20 °C overnight, and centrifuged. Supernatants were transferred to LC-MS autosampler vials for analysis.

Metabolites were analyzed using a Q Exactive hybrid quadrupole-Orbitrap mass spectrometer coupled to a Vanquish Flex UHPLC system (Thermo Fisher Scientific). Chromatographic separation was performed using a SeQuant ZIC-pHILIC column (2.1 × 150 mm, 5 µm particle size; MilliporeSigma) equipped with a ZIC-pHILIC guard column (20 × 2.1 mm). The injection volume was 8 µL. Mobile phase A consisted of 20 mM ammonium carbonate containing 0.1% ammonium hydroxide (v/v; pH approximately 9.1), and mobile phase B consisted of acetonitrile. The flow rate was 0.150 mL/min. The gradient was initiated at 80% B and decreased to 20% B over 20 min, returned to 80% B over 0.5 min, and was maintained at 80% B for 7 min. A 2 min pre-equilibration period was used before sample injection, and the flow rate was increased to 0.300 mL/min during re-equilibration from 24.5 to 26.5 min, as previously described^32^. The mass spectrometer was operated in full-scan polarity-switching mode from 1 to 20 min. The spray voltage was set to 3.0 kV, with the heated capillary and HESI probe maintained at 275 °C and 350 °C, respectively. Sheath, auxiliary, and sweep gas flow rates were set to 40, 15, and 1 arbitrary units, respectively. Spectra were acquired over an m/z range of 70-1,000 at a resolution of 70,000, with an automatic gain control target of 1 × 10^6^ and a maximum injection time of 200 ms^32^.

### Metabolomic Data Processing

LC–MS data were processed by the University of Iowa Metabolomics Core Facility using TraceFinder version 5.2 (Thermo Fisher Scientific). Metabolites were identified using the University of Iowa Metabolomics Core standard-confirmed in-house metabolite library. Signal drift correction was performed using an in-house R-based workflow, and metabolite ion intensities were normalized to the sum of all measured metabolite ion signals within each sample. Statistical analysis was performed using unpaired t test in GraphPad Prism 10 (GraphPad, San Diego, CA, USA). Statistical significance was defined as *p* < 0.05.

### PBMC Coculture Assay

Human peripheral blood mononuclear cells (PBMCs) were obtained from healthy donors from the UNMC Elutriation Core. PBMCs were differentiated into macrophages in the presence of 50 ng/mL macrophage-colony stimulating factor (M-CSF; 300-25, PeproTech) for 6 days. Following differentiation, macrophages were exposed for 48 h to conditioned media collected from untreated RBE cells or cells treated with APCP (100 µM) or quemliclustat (100 nM). Following conditioned media exposure, macrophages were harvested and analyzed by flow cytometry for expression of macrophage and activation-associated markers, including CD45, CD68, CD86, and CD163. The antibodies used are listed in **Supplementary Table 1**.

### Flow Cytometry

Following harvest, cells were centrifuged, washed, and resuspended in 1× PBS. To minimize nonspecific Fc receptor-mediated antibody binding, cells were incubated with human Fc receptor blocking reagent (422302, BioLegend) for 10 min on ice. Cells were stained with LIVE/DEAD Fixable Blue Dead Cell Stain (L34962, Invitrogen) for 30 min, followed by washing with 1× PBS and centrifugation at 500 × g for 5 min.

For surface staining, cells were incubated with fluorophore-conjugated extracellular antibodies in an equal-volume mixture of Flow Staining Buffer (0.5% BSA in PBS) and Brilliant Stain Buffer (563794, BD Horizon) for 30 min on ice. Cells were subsequently washed three times with Flow Staining Buffer and centrifuged at 500 × g for 5 min. Samples were then fixed with IC Fixation Buffer (00-8222-49, eBioscience), briefly vortexed, and incubated for 30 min at room temperature.

For intracellular CD68 staining, fixed cells were permeabilized and incubated with the corresponding antibody in an equal volume mixture of 1× Permeabilization Buffer (00-8333-56, eBioscience) and Brilliant Stain Buffer. Following staining for 30 min on ice, cells were washed three times with Flow Staining Buffer and resuspended in 0.5% BSA/PBS for acquisition. Flow cytometric data were acquired on a BD LSRFortessa flow cytometer and analyzed using FlowJo software (v10.10.0). Statistical analysis was performed using paired one-way repeated measures ANOVA with Tukey’s multiple comparisons test using GraphPad Prism 10 (GraphPad, San Diego, CA, USA). Statistical significance was defined as *p* < 0.05.

## Data Availability Statement

The human CCA datasets were accessed through cBioPortal for Cancer Genomics^18–20^. Multiple CCA cohorts (Study ID: chol_icgc_2017, chol_jhu_2013, chol_msk_2018, chol_nccs_2013, chol_nus_2012, chol_tcga, ihch_ismms_2015, ihch_msk_2021, ihch_mskcc_2020, and ihch_smmu_2014) were analyzed. The human iCCA RNA sequencing dataset (FU-iCCA Cohort) was used to investigate associations and clinical outcomes^21^. The data generated in this study are available within the article and its supplementary data files or upon request from the corresponding author.

