## Supplemental Data for "Oncogenic KRAS Promotes Desmoplastic and Immune Suppressive Remodeling Through CD73-Adenosine Signaling in Intrahepatic Cholangiocarcinoma"

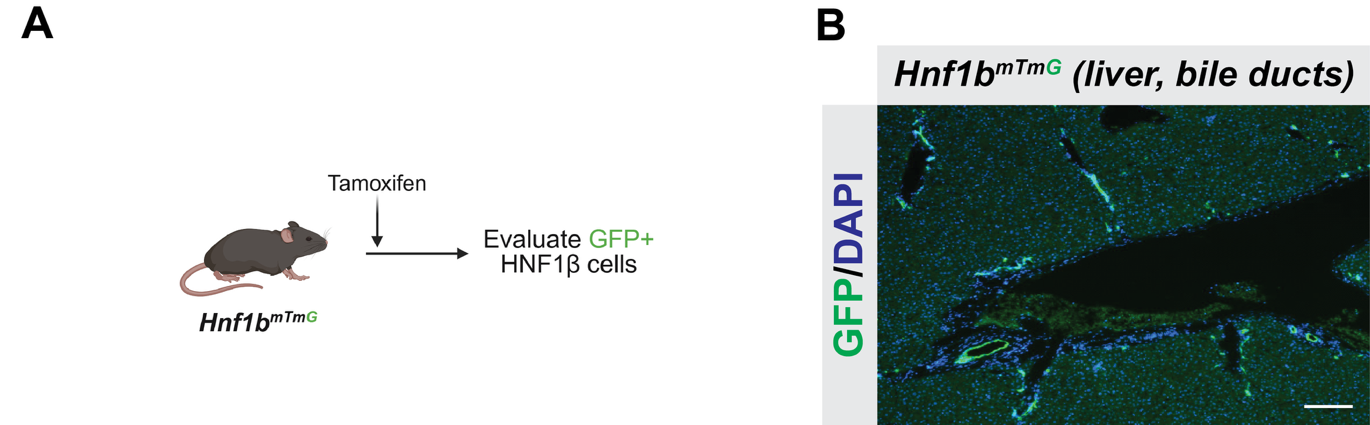
**SUPPLEMENTARY FIGURES**

**Supplementary Figure 1. Validation of HNF1β lineage targeting.** (**A**) *Rosa^mTmG^*;*Hnf1b*-*CreER^T2^* (*Hnf1b^mTmG^)* reporter mice to determine the hepatic cell populations targeted by *Hnf1b-CreER^T2^* after tamoxifen-induced recombination. (**B**) Representative immunofluorescence showing GFP^+^ HNF1β-lineage bile ducts and absence of GFP expression in hepatocytes. Scale bar is 50 μm.

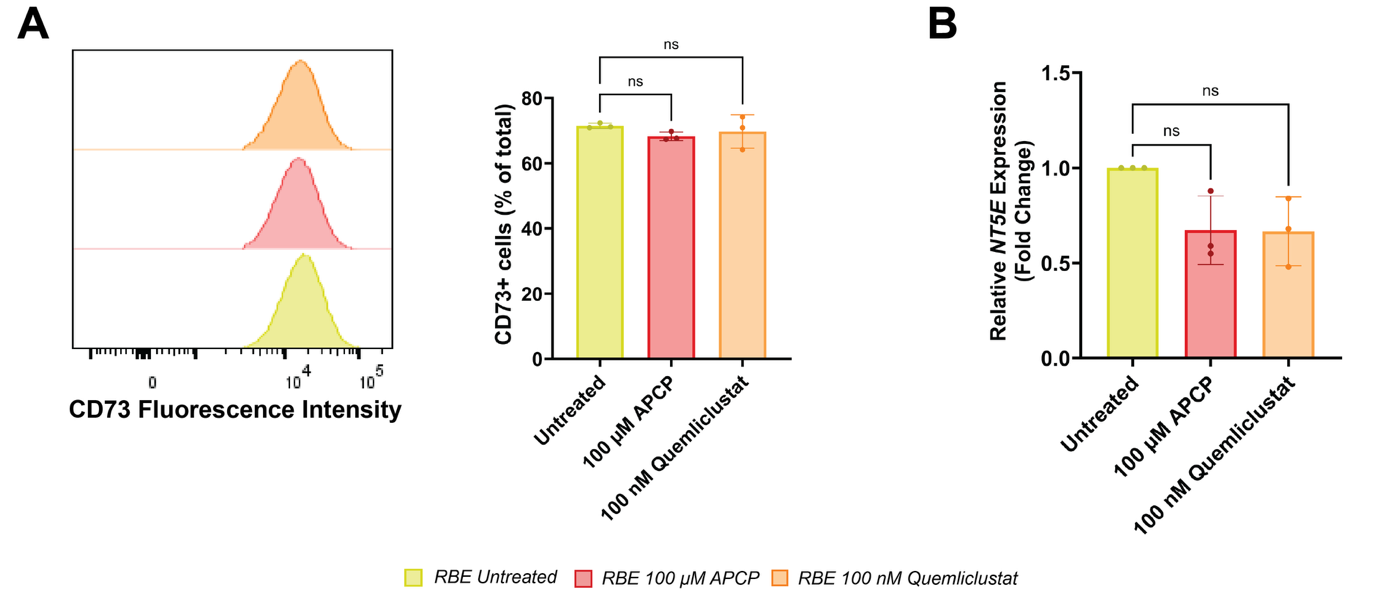
**Supplementary Figure 2. *In vitro* characterization of surface CD73 and *NT5E* expression following pharmacologic CD73 inhibition.** (**A**) Representative flow cytometry histograms of CD73 surface expression in untreated RBE cells and RBE cells treated for 48 h with APCP (100 µM) or quemliclustat (100 nM), with quantification of the frequency of CD73-positive cells. (**B**) Relative *NT5E* expression in RBE cells treated with APCP (100 µM) or quemliclustat (100 nM) compared with untreated cells. Statistical analysis was performed using paired one-way repeated measures ANOVA with Tukey’s multiple comparisons test (n = 3 independent experiments). Data are presented as mean ± SD. ns, not significant.

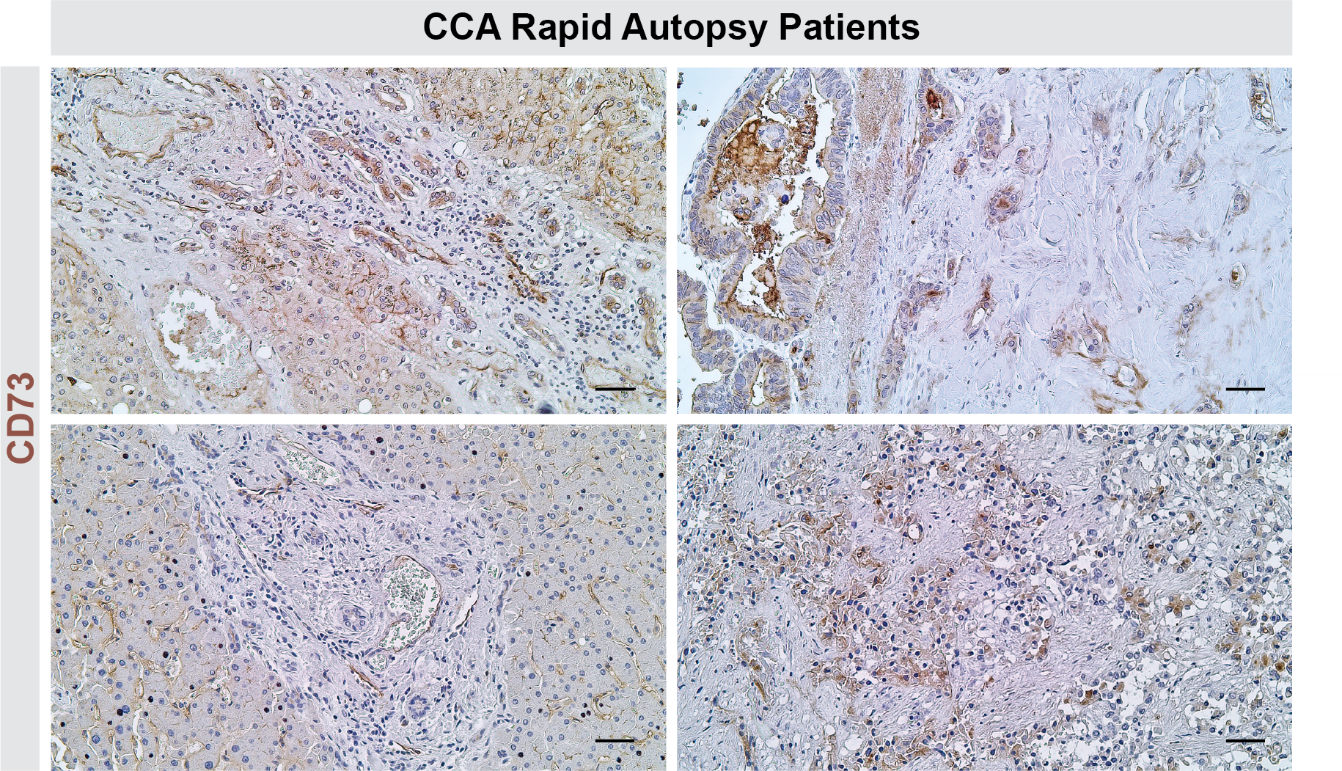

**Supplementary Figure 3. Epithelial CD73 expression in CCA Rapid Autopsy Patient Donors.** IHC staining for CD73 in human CCA rapid autopsy donor liver sections. Scale bars are 50 µm.

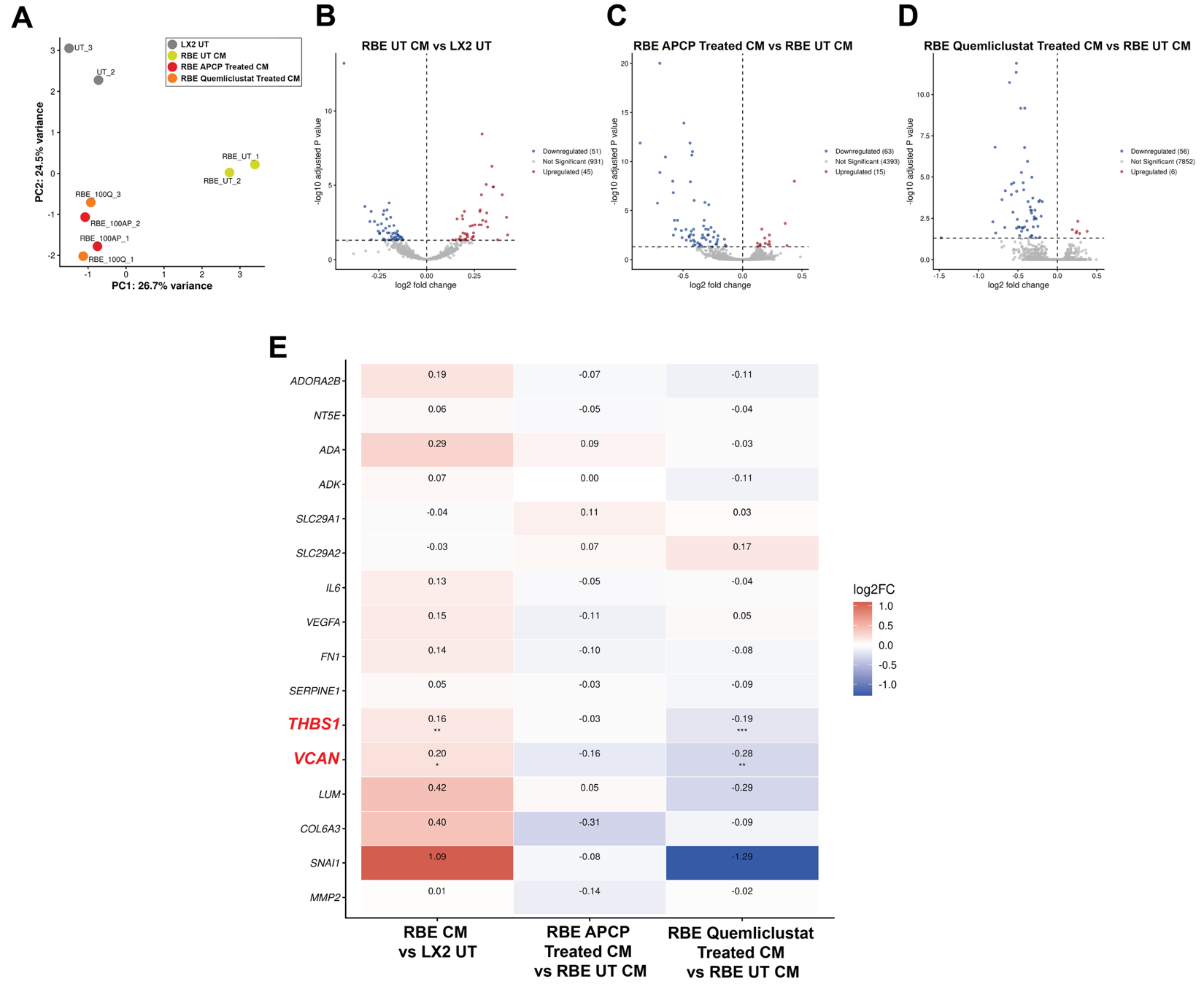

**Supplementary Figure 4. Transcriptomic profiling of LX2 fibroblasts exposed to conditioned media from CD73-inhibited CCA cells.** (**A**) Principal component analysis of RNA-seq profiles from untreated LX2 cells and LX2 cells exposed to conditioned media from untreated (UT) RBE cells or RBE cells treated with APCP or quemliclustat. Volcano plots showing differential gene expression in LX2 cells exposed to (**B**) untreated RBE CM versus untreated LX2 cells, (**C**) APCP-treated RBE CM versus untreated RBE CM, and (**D**) quemliclustat-treated RBE CM versus untreated RBE CM. Differential expression was analyzed using DESeq2 with the Wald test. Genes with adjusted *p* < 0.05 and positive or negative log2 fold change were classified as upregulated or downregulated, respectively; no log2 fold-change threshold was applied. Genes with adjusted p ≥ 0.05 are shown in gray. (**E**) Heatmap showing log2 fold changes of selected adenosine signaling, inflammatory, fibroblast, and extracellular matrix-associated genes across the indicated comparisons (n = 2 independent experiments). **p* < 0.05; ***p* < 0.01; ****p* < 0.001.

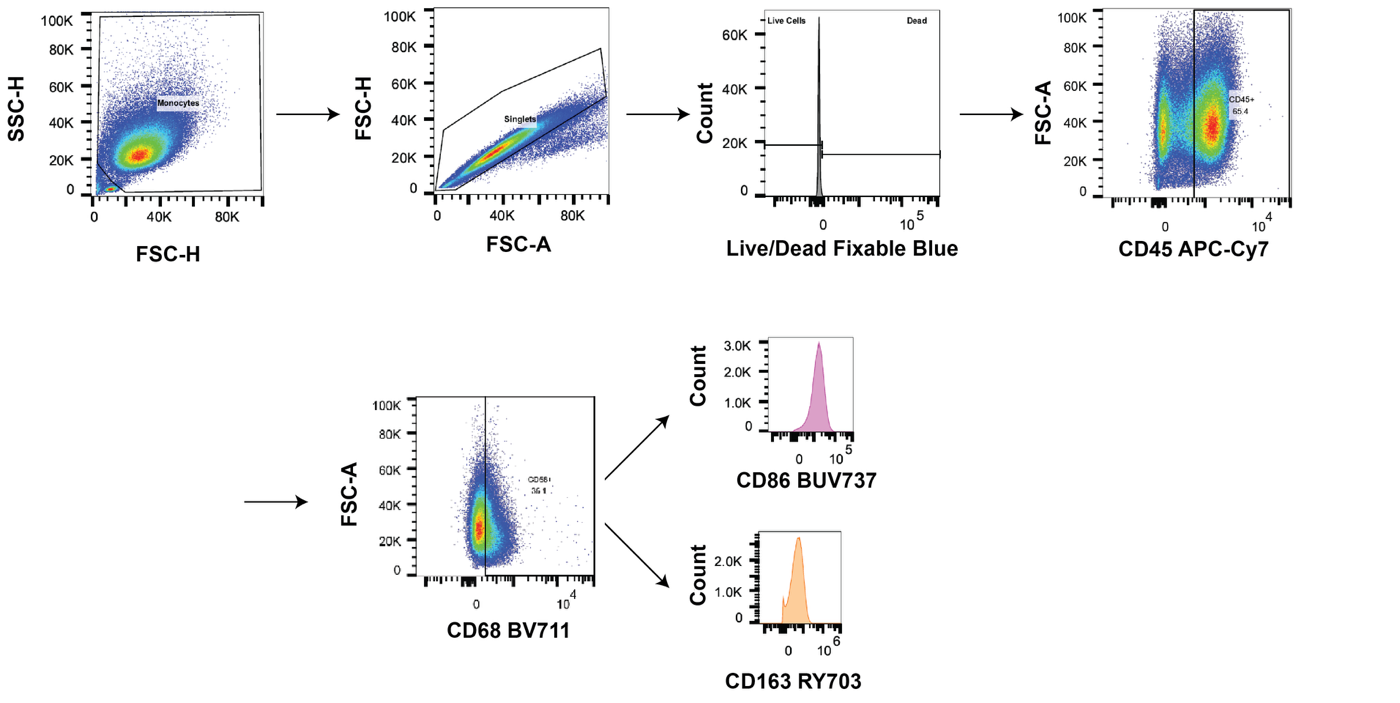

**Supplementary Figure 5. Flow cytometry gating strategy for analysis of PBMC-derived macrophage polarization.** Representative gating strategy used to identify singlets → live cells → CD45+ cells → CD68+ macrophages → CD86^+^ or CD163^+^ populations. The gating strategy shown is representative of n = 3 independent experiments.

**SUPPLEMENTARY MATERIALS**

**The following BioRender License Numbers are in the publication:**

Fig 1C - ZE2AJCPFJF

Fig 1E - BP2AJCPJ44

Fig 3A - ZG2AJCPOWW

Fig 4E - LK2AJCPUG6

Fig 5E - VO2AJCPYC9

SF 1A - ON2AJCQ27N

**Supplementary Table 1. Antibodies used in this work.**

| **Antibody** | **Dilution** | **Source** | **Identifier** |
| --- | --- | --- | --- |
| pERK1/2 | 1:500 | abcam | ab214036 |
| SOX9 | 1:2000 | abcam | ab85230 |
| pan-Cytokeratin | 1:4000 | abcam | ab308262 |
| CD73 | 1:200 | CST | 13160 |
| αSMA | 1:500 | abcam | ab5694 |
| CD8α | 1:250 | abcam | ab217344 |
| Granzyme B | 1:200 | abcam | ab255598 |
| NK1.1 | 1:50 | CST | 39197 |
| CD68 | 1:100 | abcam | ab283654 |
| CD86 | 1:200 | CST | 19589 |
| CD163 | 1:500 | abcam | ab182422 |
| BB515 Mouse Anti-Human CD73 | 5 µL per test | BD Horizon | 565110 |
| APC/Cyanine7 Anti-human CD45 | 5 µL per test | BioLegend | 304014 |
| BV711 Mouse Anti-Human CD68 | 5 µL per test | BD Horizon | 565594 |
| BUV737 Mouse Anti-Human CD86 | 5 µL per test | BD Horizon | 612784 |
| RY703 Mouse Anti-Human CD163 | 5 µL per test | BD Horizon | 771470 |

**Supplementary Table 2. Primers used for RT-qPCR.**

| **Gene** | **Primer Sequence** |
| --- | --- |
| *NT5E* | FP - AGTCCACTGGAGAGTTCCTGCA  RP - TGAGAGGGTCATAACTGGGCAC |
| *ADORA2B* | FP - GCTCCATCTTCAGCCTTCTGGC  RP - AAGGACCCAGAGGACAGCAATG |
| *TGFβ1* | FP - TACCTGAACCCGTGTTGCTCTC  RP - GTTGCTGAGGTATCGCCAGGAA |
| *FAP* | FP - GGAAGTGCCTGTTCCAGCAATG  RP - TGTCTGCCAGTCTTCCCTGAAG |
| *RPLP0* | FP - TGGTCATCCAGCAGGTGTTCGA  RP - ACAGACACTGGCAACATTGCGG |
